# Two Histories in One Herd: Bone Histology Reveals Recent Reassembly of a Dinosaur Group

**DOI:** 10.64898/2026.12.01.770052

**Authors:** Ning Yan, Natalia Jagielska, Rui Pei, Shuo Wang

## Abstract

Dynamic demographic changes are rarely documented in the fossil record because reliable proxies for spatiotemporal behaviours are scarce, and dinosaurs are no exception. Here we examine femoral histology in five individuals from a monospecific assemblage of *Sinornithomimus dongi* from the Upper Cretaceous Wulansuhai Formation of Inner Mongolia, China. Although these individuals represent juvenile to subadult ontogenetic stages, their growth-disturbance records differ. Three individuals preserve double lines of arrested growth (double LAGs), whereas the remaining two lack recognizable double LAGs. Among the three individuals with double LAGs, two exhibit closely corresponding estimated timings of growth disturbances, while the third records repeated disturbances with a different estimated timing of its most recent event. These differences suggest that individuals associated at death may have experienced distinct environmental disturbances earlier in their lives. This histological heterogeneity is consistent with a possible subgroup-fusion scenario, in which individuals with different prior growth histories became associated before the mortality event. Comparative bone histology, when considered alongside ontogenetic and taphonomic evidence, may therefore provide insights into changes in social group composition in extinct vertebrates. These findings offer a new osteohistological perspective on potential social group reassembly in non-avialan dinosaurs and highlight the possibility of flexible group membership within juvenile-dominated herds.

## 1. Introduction

Group living is widespread among animals and provides ecological benefits such as cooperative foraging, predator avoidance, and buffering against the risks associated with solitary living (Hughey et al., 2018; Krause and Ruxton, 2002). Dinosaurs likewise exhibited diverse forms of social behavior, with evidence of gregariousness reported in hadrosaurids (Horner et al., 2000), sauropods (Myers and Fiorillo, 2009), ceratopsians (Zhao et al., 2007), and non-avialan theropods (Kobayashi and Lü, 2003; Varricchio et al., 2008). Some taxa appear to have formed family-based groups consisting of adults and juveniles, suggesting parental care or prolonged postnatal association (Horner et al., 2000), whereas others are represented by larger monospecific cohorts of individuals at similar ontogenetic stages (Kobayashi and Lü, 2003; Varricchio et al., 2008). Such assemblages preserve a snapshot of social association and demographic structure at the time of death, but offer limited insight into the dynamics of group formation, fission and fusion (Hone et al., 2014).

*Sinornithomimus dongi* provides an opportunity to address this gap. This ornithomimosaur from the Upper Cretaceous Wulansuhai Formation of Inner Mongolia, China, is known from two well-preserved monospecific assemblages dominated by juvenile and subadult individuals (Kobayashi and Lü, 2003; Varricchio et al., 2008). Although interpreted as evidence of gregarious behavior, these assemblages leave unresolved whether individuals had remained together over extended periods or assembled shortly before death (Bradley, 2015; Ibiricu et al., 2013; Isles, 2009; Jablonski and Shubin, 2015). Bone histology offers a potential means of reconstructing their recent histories, as episodes of physiological or environmental stress may leave identifiable signatures in cortical bone (Buffrénil et al., 2021; Chinsamy-Turan, 2005; Cullen et al., 2020; Francillon-Vieillot et al., 1990; Köhler and Moyà-Solà, 2009; Starck and Chinsamy, 2002).

Previous histological research on *S. dongi* has established a framework for interpreting its ontogenetic development and growth dynamics (Yan et al., 2026). Building on this framework, we investigate the recent history of one assemblage by comparing femoral histology among five individuals of different ontogenetic stages. We find that some individuals of different ages share evidence of a similar growth disturbance, whereas others show no corresponding signature. This pattern suggests that individuals with different recent histories came together shortly before death, consistent with a recent episode of group fusion. Our findings highlight the potential of bone histology to reconstruct dinosaur group dynamics that are otherwise difficult to infer from the fossil record.

## 2. Material and methods

### 2.1 Sampling

The present study reexamines the femoral histological sections of five *Sinornithomimus dongi* specimens (IVPP V11797-10, V11797-11, V11797-12, V11797-13, and V11797-14) from a single monospecific assemblage in the Upper Cretaceous Wulansuhai Formation, Inner Mongolia, China. These specimens are housed at the Institute of Vertebrate Paleontology and Paleoanthropology (IVPP), Chinese Academy of Sciences. Specimen preservation, sampling rationale and the original histological dataset are described in detail by Yan et al. (2026); the assemblage context is documented by Kobayashi and Lü (2003) and Varricchio et al. (2008).

The present analysis focuses specifically on interindividual differences in the occurrence and spacing of double LAGs, using the previously published histological dataset as its primary source.

### 2.2 Transverse section preparation

Femoral samples were obtained from the mid-diaphysis, and transverse thin sections were prepared and examined using the procedures detailed by Yan et al. (2026). The same histological preparations and micrographs were reexamined here, with particular attention to the presence, distribution, and spacing of lines of arrested growth (LAGs), especially closely paired LAGs (double LAGs) in the outer cortex (Chinsamy et al., 2020). Histological terminology follows Francillon-Vieillot et al. (1990) and Chinsamy-Turan (2005).

### 2.3 Age estimation

Ontogenetic ages and growth-stage assignments follow the femoral LAG counts, corrections for growth marks lost to medullary expansion(Han et al., 2024), and growth reconstructions reported by Yan et al. (2026), providing a consistent developmental framework for evaluating interindividual variation in growth-mark patterns (Castanet, 1990; Chinsamy, 1995; Horner et al., 1999; Hübner, 2012). No independent age-estimation model was developed for the present study.

### 2.4 Growth rate estimation

Body mass estimates and growth trajectories for *Sinornithomimus dongi* were obtained from Yan et al. (2026), using femoral measurements, histologically inferred ages and allometric relationships (Anderson et al., 1985; Campione et al., 2014; Campione, 2017; Christiansen, 1999; Kilbourne and Makovicky, 2010). Their best-fitting Boltzmann growth model, incorporating additional individuals from the IVPP and LHP assemblages, was used here to place the observed double-LAG patterns within an ontogenetic framework.

To further evaluate the temporal relationships represented by double LAGs, two distances were measured in the three specimens preserving paired growth marks. D1 was defined as the distance between the two lines forming a double LAG, whereas D2 was measured from the outer line of the pair to the periosteal surface (Fig. 3). These distances represent the thickness of cortical bone deposited between the paired growth marks and after the formation of the outer growth mark, respectively. Measurements were made along radial transects within the preserved cortical bone. For each specimen, the distances were measured along multiple radial transects within the same cortical region, and mean values were calculated to minimize variation associated with differences in local bone deposition. The average rate of periosteal bone deposition was estimated from the cortical thickness between successive annual LAGs, assuming an interval of one year between them, as follows:

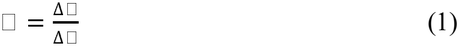

where (R) is the estimated average rate of periosteal bone deposition (μm/year), Δr is the radial thickness of cortical bone deposited between two successive annual LAGs (μm), and Δt is the corresponding time interval, assumed to be as one year. The deposition times corresponding to D1 and D2 were then estimated using the following equations:

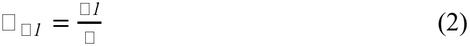

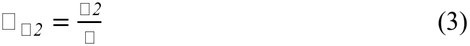

where t_D1_ represents the estimated duration of bone deposition between the paired LAGs and t_D2_ represents the estimated duration of subsequent bone deposition between the outer LAG and the periosteal surface. These calculations assume that the average periosteal deposition rate estimated from adjacent annual LAGs approximates the rate of cortical deposition during the intervals represented by D1 and D2. Because bone deposition rates may vary with ontogenetic stage, physiological condition, and cortical position, the estimated durations are approximate and subject to uncertainty.

## 3. Results

### 3.1 Distribution of double growth marks

Examination of femoral cortical growth marks in five *Sinornithomimus dongi* individuals from the same assemblage revealed marked interindividual variation in the occurrence of double lines of arrested growth (double LAGs). A single double-LAG pair was observed in each of IVPP V11797-12 and IVPP V11797-11, whereas two distinct pairs were present in the largest sampled individual, IVPP V11797-10 (Figs. 2 and 3a). The remaining two specimens, IVPP V11797-14 and IVPP V11797-13, preserve identifiable individual LAGs but lack comparable paired growth marks in the examined cortical sections (Fig. 3). These observations indicate that double LAGs occur in individuals representing different ontogenetic stages, with no apparent restriction to a particular body-size class. The variation in their occurrence and number suggests that individuals within the same assemblage experienced different patterns of growth interruption during ontogeny (Yan et al., 2026).

**Figure 1.**
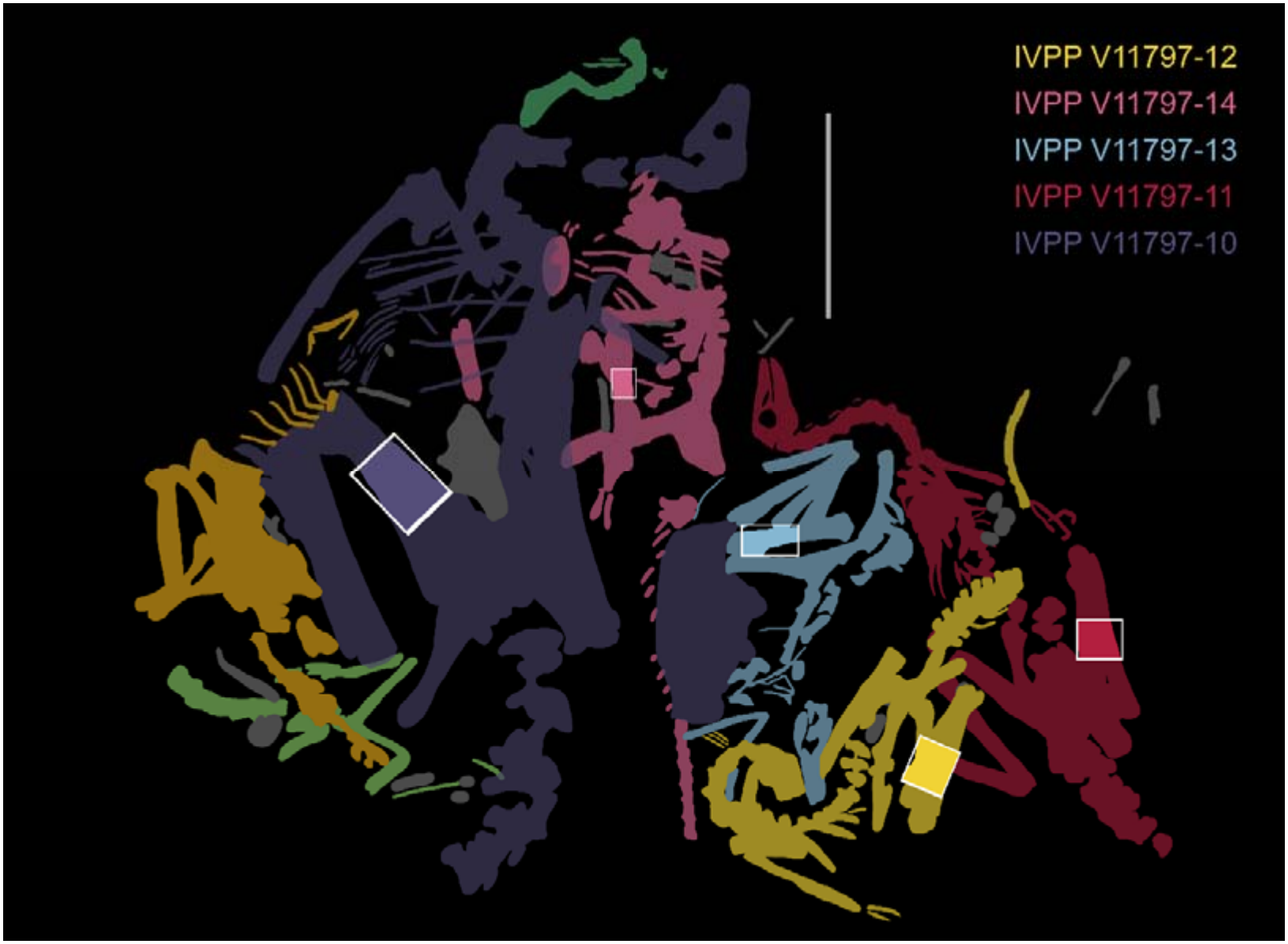
Colour-coded skeletal map of five *Sinornithomimus dongi* individuals preserved in the IVPP V11797 mortality assemblage [6]. The skeletal remains of IVPP V11797-12 (yellow), IVPP V11797-14 (pink), IVPP V11797-13 (light blue), IVPP V11797-11 (red), and IVPP V11797-10 (purple) are distinguished by colour, with specimen numbers indicated in corresponding colours. White rectangles indicate the femoral sampling locations, with lighter shading within each rectangle highlighting the sampled region of the corresponding specimen. The white vertical line indicates a scale of 30 cm. Schematic modified from the original fossil slab photograph. **Image credit: Natalia J**.

**Figure 2.**
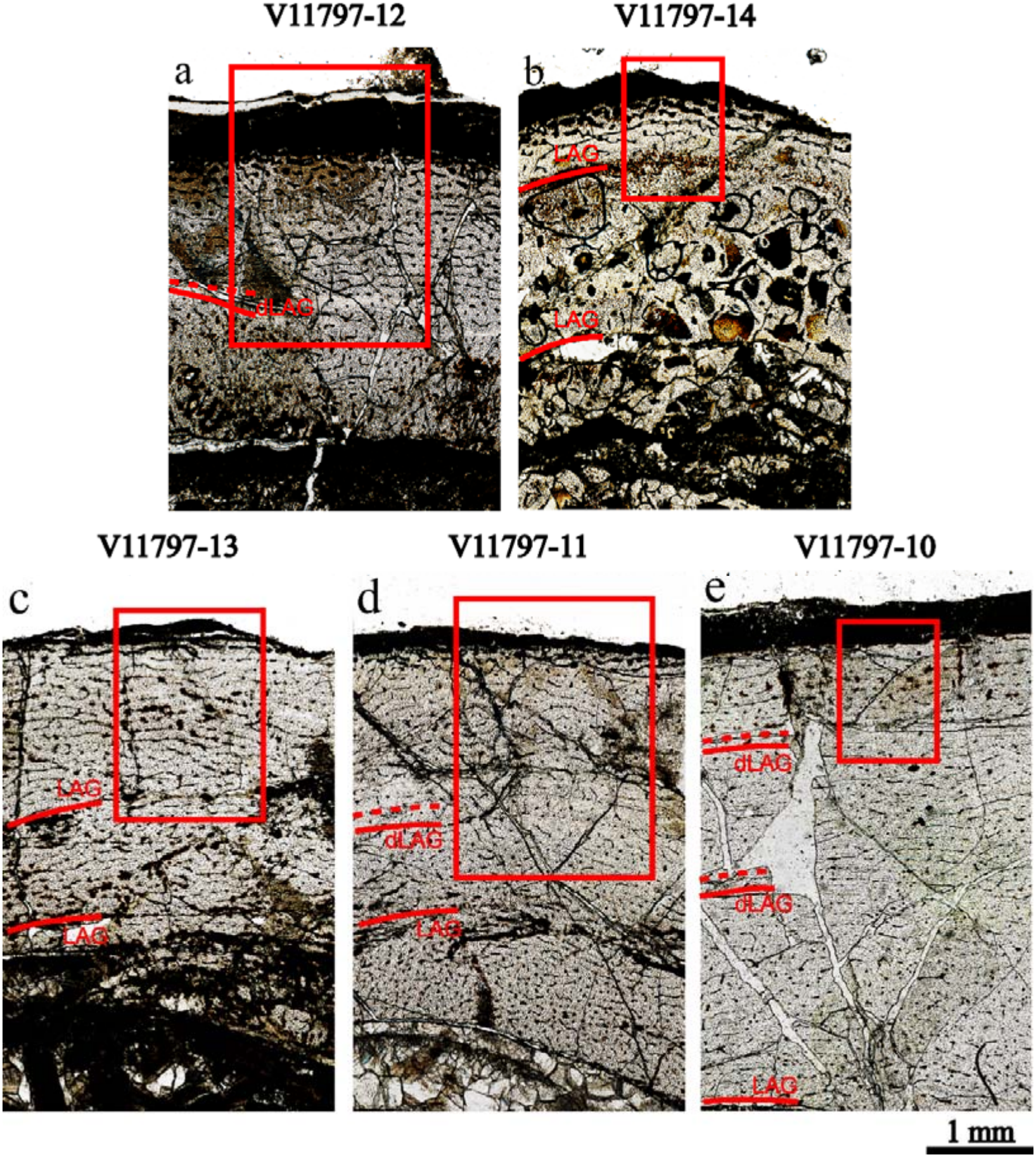
Femoral cortical histology of five *Sinornithomimus dongi* individuals from the IVPP mortality assemblage. (a–e) Transverse sections showing the femoral cortex from the medullary margin to the periosteal surface in IVPP V11797-12 (a), IVPP V11797-14 (b), IVPP V11797-13 (c), IVPP V11797-11 (d), and IVPP V11797-10 (e). Double lines of arrested growth (double LAGs) are identified in (a), (d), and (e), whereas (b) and (c) preserve individual LAGs without comparable paired growth marks. Red solid lines indicate LAGs, and red dashed lines mark the additional lines forming double-LAG pairs. Red rectangles indicate the regions selected for detailed examination in Figure 3. Scale bar = 1 mm.

**Figure 3.**
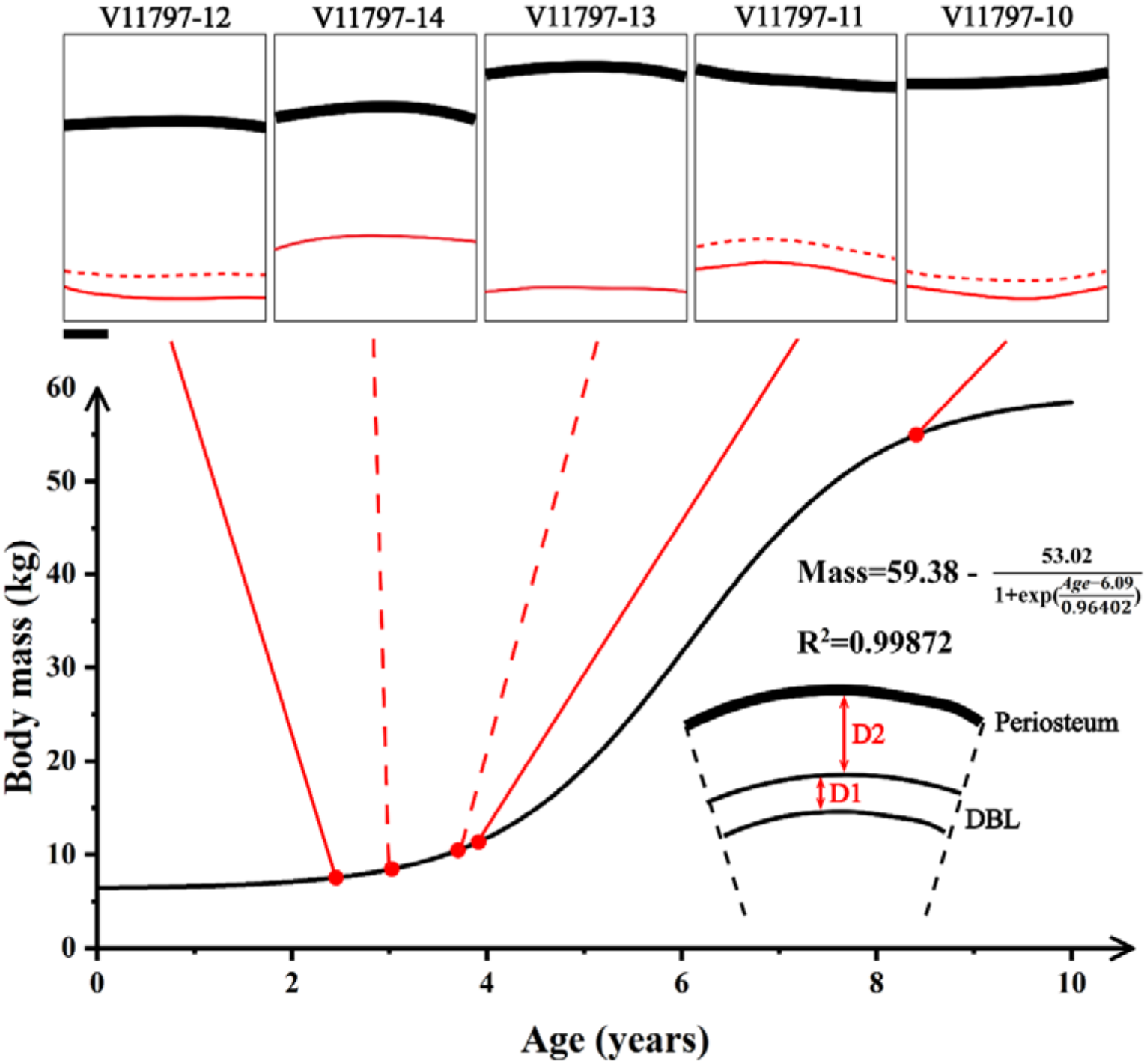
Interindividual variation in double growth marks and reconstructed body-mass growth in five *Sinornithomimus dongi* individuals. Schematic representations of femoral cortical growth marks in IVPP V11797-12, IVPP V11797-14, IVPP V11797-13, IVPP V11797-11, and IVPP V11797-10, arranged from left to right. Double lines of arrested growth (double LAGs) are present in IVPP V11797-12, IVPP V11797-11, and IVPP V11797-10, whereas IVPP V11797-14 and IVPP V11797-13 lack comparable paired growth marks. (b) Reconstructed body-mass growth curve showing the estimated ontogenetic positions of the five specimens. Red solid lines connect specimens preserving double LAGs to their corresponding positions on the growth curve, whereas red dashed lines indicate specimens without double LAGs. The lower-right inset illustrates the measurement of D1, the distance between paired LAGs, and D2, the distance from the outer LAG of the double-LAG pair to the periosteal surface.

### 3.2 Quantitative comparison of double-LAG spacing

Unless otherwise indicated, measurements of D1 and D2 were obtained from the outermost double-LAG pair in each of the three specimens preserving double LAGs (Table 1). D1 values are 269 μm in IVPP V11797-12, 324 μm in IVPP V11797-11, and 127 μm in IVPP V11797-10, with corresponding D2 values of 1464 μm, 1529 μm, and 866 μm, respectively (Table 1). The estimated periosteal bone deposition rates (R) for these specimens are 2042, 2135, and 1511 μm/year during the formation of the corresponding double-LAG pairs, respectively (Table 1). Both D1 and D2 show strong positive correlations with the corresponding estimated periosteal deposition rates R (Pearson‘s □_□*1*_ = *0.99085* (□ = *3*), □ = *0.08618*; □_□*2*_ = *0.99877* (□ = *3*), □ = *0.03153*) (Table 1). Individuals with higher estimated periosteal deposition rates exhibit greater spacing between the paired growth marks and greater cortical thickness external to the outermost growth mark (Table 1). However, when the inner double-LAG pair in IVPP V11797-10 was used for comparison, together with the estimated periosteal deposition rate corresponding to its formation, the correlations were no longer statistically significant (□_□*1*_ = *0.86881* (□ = *3*), □ = *0.32977*; □_□*2*_ = −*0.69817* (□ = *3*), □ = *0.508*). These results suggest that double-LAG spacing may be associated with the local periosteal deposition rate at the time of growth-mark formation, although this relationship remains tentative given the limited sample size.

Deposition times were calculated from D1, D2, and R using equations (2) and (3). The estimated t_*D1*_ values are 0.1317, 0.1518, and 0.0841 years in IVPP V11797-12, IVPP V11797-11, and IVPP V11797-10, respectively, with corresponding t_*D2*_ values of 0.7169, 0.7162, and 0.5731 years in the same three specimens. These estimates indicate that bone deposition between the paired LAGs lasted approximately 1-2 months, followed by a further 7-~9 months of cortical deposition before death. The estimated intervals are closely comparable between IVPP V11797-12 and IVPP V11797-11, particularly for tD2 (0.7169 and 0.7162 years, respectively), whereas IVPP V11797-10 exhibits shorter estimated intervals for both measurements.

## 4. Discussion

### 4.1 Temporal correspondence of growth disturbances

The close similarity in periosteal bone deposition rates (R), double-LAG spacing (D1), and post-double-LAG cortical thickness (D2) between IVPP V11797-11 and IVPP V11797-12 suggests that these individuals may have experienced a common environmental disturbance. Their estimated periosteal deposition rates are comparable (2135 and 2042 μm/year, respectively) (Table 1), providing a basis for comparing the timing of growth-mark formation. The similar D1 values indicate comparable estimated intervals of cortical bone deposition between the paired LAGs in these specimens (Table 1). More importantly, the close correspondence in D2 values, together with the similar deposition rates, indicates that both individuals experienced nearly identical estimated intervals of cortical deposition following the outermost double LAGs and before death (Table 1). Their occurrence within the same mortality assemblage suggests that they may have died within a relatively short interval (Kobayashi and Lü, 2003), providing a potential common temporal reference for comparing their growth records. Under this assumption, the close temporal correspondence between their growth disturbances is particularly noteworthy given their different ontogenetic stages and is consistent with an environmental disturbance shared by individuals at different stages of growth (Chapelle et al., 2021; Köhler et al., 2012). Although minor differences in growth-mark spacing may reflect individual variation in growth rates or physiological responses (Chinsamy, 1995; Cullen et al., 2021), the similarity in the estimated timing of these disturbances makes an explanation based solely on independent physiological changes less compelling. Shared external factors, such as temporary resource limitation or other environmental conditions affecting bone deposition, may therefore have contributed to the observed growth disturbances (Köhler and Moyà-Solà, 2009; Tütken et al., 2004), although the specific cause remains uncertain.

In contrast to the temporal correspondence observed between IVPP V11797-11 and IVPP V11797-12, IVPP V11797-10 presents a more complex growth record, with two distinct double-LAG pairs suggesting that growth disturbances may have occurred repeatedly during ontogeny (Chapelle et al., 2021; Cullen et al., 2021). The shorter estimated interval of cortical deposition following the outermost double LAG further suggests that this disturbance occurred more recently before death than those recorded in IVPP V11797-11 and IVPP V11797-12, assuming broadly comparable times of death.

Importantly, exposure to the same environmental disturbance does not necessarily produce identical histological responses among individuals. Even within a single social group, differences in ontogenetic stage, nutritional condition, physiological tolerance, and individual growth rate may affect whether a temporary disturbance produces recognizable growth marks in bone tissue (Barta et al., 2022; Chapelle et al., 2021; Köhler et al., 2012). Nevertheless, the presence of recognizable double LAGs indicates marked interruptions in bone deposition, although the underlying causes remain uncertain. In addition, the temporal comparisons rely on estimated deposition rates, which may have varied during periods of physiological stress, thereby introducing uncertainty into the inferred timing of growth disturbances (Cullen et al., 2021; Myhrvold, 2013; Starck and Chinsamy, 2002). Accordingly, the contrasting growth record of IVPP V11797-10 does not exclude its exposure to environmental disturbances also experienced by IVPP V11797-11 and IVPP V11797-12 (Sanchez et al., 2010). Taken together, the close temporal correspondence between the latter two individuals supports the possibility of a shared environmental disturbance, whereas the variation among all three individuals highlights the difficulty of reconstructing common environmental exposure solely from growth-mark patterns. These observations also raise the question of whether differences in individual growth histories might reflect changes in group composition prior to death.

### 4.2 Implications for social group reassembly

The differences in growth-disturbance histories among the three individuals raise the possibility that the final *Sinornithomimus dongi* assemblage included individuals with distinct prior environmental experiences. One possible explanation is that individuals from previously separate social units became associated within the same herd before the mortality event. Such an association could account for the coexistence of individuals with contrasting growth histories within a single mortality assemblage, although differences in histological records alone cannot establish their previous social affiliations.

Such a process would be consistent with fission–fusion dynamics documented in extant gregarious vertebrates, where social groups may divide or merge in response to changes in resource availability, environmental conditions, or predation risk (Ahmim and Labiod, 2020; Crook et al., 1976; Krause and Ruxton, 2002; Silk, 2007; Turgeon et al., 2024; Zhao et al., 2024). Previous studies have established that *Sinornithomimus dongi* formed juvenile-dominated assemblages (Kobayashi and Lü, 2003; Varricchio et al., 2008; Yan et al., 2026). Although these assemblages provide evidence of gregariousness, they offer limited information on whether group composition remained stable over time. The contrasting growth histories documented here raise the possibility that group membership was flexible, potentially involving the association of individuals or smaller social units with different prior histories. If such reassembly occurred, the juvenile-dominated groups of *Sinornithomimus dongi* may have comprised individuals that joined the group at different stages of their lives and had not necessarily remained together since hatching (Kobayashi and Lü, 2003; Varricchio et al., 2008; Yan et al., 2026). This suggests that juvenile-dominated grouping in this taxon may have been compatible with changes in group membership over time.

The potential advantages of group living may help explain why individuals from previously separate social units might have formed new associations (Aureli et al., 2008; Krause and Ruxton, 2002; Silk, 2007; Sueur et al., 2011). In extant gregarious vertebrates, group living can provide adaptive benefits through enhanced predator detection, collective defense, and improved access to information during foraging (Crook et al., 1976; Hone et al., 2014; Silk, 2007; Zhao et al., 2007). Individuals from disrupted or reduced groups may therefore benefit from joining other conspecifics, particularly when the advantages of group living outweigh the costs of increased competition. In *Sinornithomimus dongi*, the association of previously separate individuals or social units may similarly have allowed individuals to maintain the benefits of group living following changes in group membership. However, the potential advantages of such associations would likely have depended on group size and composition, which can influence the balance between collective benefits and competition (Aureli et al., 2008; Krause and Ruxton, 2002; Lehmann et al., 2006; Sueur et al., 2011).

Nevertheless, the social reassembly hypothesis remains tentative because contrasting growth histories do not necessarily indicate different prior social affiliations (Chinsamy, 2023; Cullen et al., 2021). Individuals within the same social group may exhibit different physiological responses to shared environmental conditions (Barta et al., 2022; Chapelle et al., 2021; Cullen et al., 2021), potentially resulting in the formation of recognizable double LAGs in some individuals but not in others. This possibility may also account for the absence of double LAGs in IVPP V11797-13 and IVPP V11797-14, although their absence does not establish whether these individuals experienced the same environmental disturbances as those that formed such marks. Furthermore, the precise timing of any proposed group fusion cannot be established from the preserved growth records. These uncertainties limit the extent to which social reassembly can be inferred from the available fossil evidence, although they do not exclude it as a possible explanation for the contrasting growth histories.

Beyond the proposed reassembly of *Sinornithomimus dongi* herds, these findings highlight the potential of comparative bone histology to inform hypotheses about social organization in extinct vertebrates (Mooney et al., 2025; Reisz et al., 2005; Zhao et al., 2013). In a monospecific mortality assemblage, comparisons of individual growth records may reveal differences in prior environmental experiences that are difficult to identify from skeletal association alone. When considered alongside ontogenetic and taphonomic evidence, comparative growth records may provide additional context for exploring possible variation in individual life histories and its potential implications for social group organization (Chinsamy, 2023; Tomassini et al., 2020; Wosik and Evans, 2022).

## 5. Conclusion

Femoral histology of five *Sinornithomimus dongi* individuals reveals variation in growth-disturbance records within a single mortality assemblage. IVPP V11797-11 and IVPP V11797-12 preserve closely corresponding double-LAG records consistent with a shared environmental disturbance, whereas IVPP V11797-10 exhibits two episodes of growth disturbance and a different estimated timing of its most recent disturbance. These contrasting records suggest that individuals associated at death may have experienced different environmental events earlier in their lives. Such variation is consistent with the possible reassembly of previously separate social units before the mortality event, potentially reflecting dynamic group membership within juvenile-dominated *Sinornithomimus* herds. Although prior social associations cannot be established from histological evidence alone, comparative analysis of individual growth records alongside taphonomic evidence provides a valuable approach to evaluating hypotheses about social group composition and dynamics in extinct dinosaurs.

## Acknowledgement

We thank L. Xiang and S. He (IVPP) for their assistance with sample preparation, and S. Zhang (IVPP) for help with histological sectioning. N. Zhao, H. Han, and X. Zhou (ECNU) provided support with polarized light microscopy.

## Ethics statement

This study was conducted using fossil dinosaur specimens housed at the Institute of Vertebrate Paleontology and Paleoanthropology (IVPP), Chinese Academy of Sciences. The specimens examined in this study are identified by their institutional catalogue numbers IVPP V11797, and details of their provenance, collection or acquisition dates, and current repositories are provided in reference (Kobayashi and Lü, 2003) and (Yan et al., 2026). As this research involved fossil specimens and no living animals or human participants, approval from an animal or human research ethics committee was not required. Histological sampling was conducted with permission from IVPP, where applicable. All relevant collection and sampling permissions were obtained in accordance with applicable institutional and legal requirements.

## Data Accessibility statement

The primary data are available at DRYAD: 10.5061/dryad.0k6djhbj8

